# Surrogate Biomarker-Based Endotype Stratification of Chronic Spontaneous Urticaria: A Vietnamese Cohort Study

**DOI:** 10.64898/2026.12.10.772870

**Authors:** Nhi H. Doan, Phuong T.M. Pham, Cuc T K. Nguyen, Nam P. Le, Dung T. Lai, Huong T.M. Nguyen, Duc V. Le, Doanh H. Le, Minh N. Vu

**Affiliations:** Hanoi Medical University, Hanoi, Vietnam; National Hospital of Dermatology and Venereology, Hanoi, Vietnam

**Keywords:** chronic spontaneous urticaria, endotypes, biomarkers, ASST, immune heterogeneity

## Abstract

**Background:** Chronic spontaneous urticaria (CSU) is immunologically heterogeneous, but current surrogate biomarker-based endotype frameworks may not fully capture this heterogeneity, particularly in Asian populations.

**Objective:** To characterize surrogate biomarker-defined endotypes in patients with CSU.

**Methods:** We conducted a cross-sectional study of 1,534 patients with CSU at a tertiary center. Patients were categorized into four surrogate biomarker-defined endotypes—aaCSU type 1, aiCSU type 2b, Type 1/Type 2b Overlap, and Non-classifiable—using an adapted framework. Multivariable logistic regression identified factors associated with Autologous Serum Skin Test (ASST) positivity in the Non-classifiable group.

**Results:** Non-classifiable was most prevalent (50.4%), followed by aaCSU type 1 (33.5%), Type 1/Type 2b Overlap (13.4%), and aiCSU type 2b (2.7%). Clinical characteristics differed across profiles, whereas disease activity did not. Total IgE was markedly lower in aiCSU type 2b. The Overlap group showed autoimmune-associated features, including eosinopenia (55.1%), elevated IgG anti-TPO (36.1%), and lower basophil counts. ASST was positive in 52.7% overall and 72.5% of the Non-classifiable group. Higher total IgE was independently associated with ASST positivity (aOR, 1.63; 95% CI, 1.34–1.99), whereas concomitant CIndU was associated with lower odds (aOR, 0.46; 95% CI, 0.29–0.72).

**Conclusions:** This Vietnamese cohort demonstrated substantial heterogeneity in surrogate biomarker-defined endotypes despite comparable disease activity. The Overlap group showed concurrent type I- and type IIb-associated features, consistent with an immunological continuum. The Non-classifiable group further demonstrated ASST-related heterogeneity. Integrated biomarker patterns may improve immune profiling, although functional validation is needed.

## INTRODUCTION

Chronic spontaneous urticaria (CSU) is characterized by recurrent wheals, angioedema, or both for more than 6 weeks in the absence of an identifiable trigger.^1^ CSU is increasingly recognized as an immunologically heterogeneous disease, with patients presenting with similar clinical features but differing in their underlying immune profiles.

Two major immune mechanisms have been described: autoallergic CSU (aaCSU type 1) and autoimmune CSU (aiCSU type 2b). Type 1 is characterized by autoreactive IgE against endogenous autoantigens, including IL-24, thyroid peroxidase (TPO), and thyroglobulin, whereas aiCSU type 2b is associated with IgG autoantibodies against FcεRI and/or IgE, leading to mast-cell and basophil activation.^2^ In the PURIST study, functionally defined aiCSU type 2b was identified by a positive autologous serum skin test (ASST), positive basophil activation or histamine release testing (BAT/BHRA), and IgG autoantibodies against FcεRI and/or IgE. Only a small proportion of patients fulfilled all three criteria, whereas many exhibited only one or two autoimmune features and were considered partly autoimmune. Notably, patients with fully characterized aiCSU type 2b CSU had substantially lower total IgE levels than those with partial autoimmune features, supporting low IgE as an important marker of the type IIb-associated immune profile. These findings also suggest that type I- and type IIb-associated features may coexist within individual patients. However, functional assays such as BAT and BHRA are technically demanding and not routinely available.^3^

Several routinely available biomarkers may provide complementary information for immune profiling. Low total IgE (<40 kU/L), eosinopenia (<0.05 G/L), basopenia (<0.01 G/L), elevated IgG anti-TPO (≥34 IU/mL), and ASST positivity have been associated with type IIb-associated features, although none is sufficiently specific when used alone. The CORSA study demonstrated only partial concordance between ASST and functional basophil activity, supporting interpretation of ASST alongside other clinical and laboratory findings.^4^

Building on this evidence, Sella et al. proposed a surrogate biomarker-based framework comprising type I, type IIb, Type I/IIb Overlap, and Non-Type I/IIb profiles. Type I-associated features included atopic characteristics and higher total IgE, whereas type IIb-associated features included low total IgE, autoimmune-associated biomarkers, positive ASST, and elevated anti-TPO. Patients with features from both domains were classified as Overlap, whereas those lacking sufficient features of either profile were classified as Non-Type I/IIb. This framework provides a practical approach to immune profiling using routinely available biomarkers, although these surrogate profiles do not directly confirm distinct biological endotypes. Importantly, these biomarkers may also have therapeutic relevance.^5^ Higher total IgE has been associated with a more favorable and rapid response to omalizumab, whereas low IgE combined with eosinopenia, basopenia, positive ASST or functional basophil assays, and elevated anti-TPO has been associated with poorer or delayed responses to anti-IgE therapy. Increasingly, the clinical value of immune profiling is therefore being considered not only in terms of endotype classification but also in predicting treatment response. However, current evidence remains insufficient to support routine treatment selection based on surrogate biomarkers alone.^6^

Despite increasing recognition of immune heterogeneity, the clinical relevance of surrogate biomarker-defined profiles remains incompletely characterized, particularly in Asian populations. Therefore, this study aimed to characterize these immune profiles in a large Vietnamese cohort of patients with CSU and evaluate their demographic, clinical, laboratory, and disease activity characteristics.

## METHODOLOGY

### STUDY DESIGN

This was a retrospective cross-sectional study conducted at a tertiary dermatology center. Patients with CSU who met the predefined eligibility criteria during the study period were identified from medical records and included in the analysis. Demographic, clinical, and laboratory data were retrospectively collected from the available medical records.

### STUDY POPULATION AND ELIGIBILITY CRITERIA

Patients aged ≥16 years with a confirmed diagnosis of CSU according to the 2022 EAACI/GA²LEN/EuroGuiDerm/APAAACI guideline were eligible for inclusion. Patients identified during the study period from 2023 to 2026 were included if sufficient clinical and laboratory data were available for surrogate endotype classification, including ASST results, total IgE, peripheral eosinophil and basophil counts, and serum IgG anti-TPO levels.

### SURROGATE BIOMARKER-DEFINED ENDOTYPE CLASSIFICATION

Patients were stratified into four immune profiles: aaCSU type 1, aiCSU type 2b, Type 1/AiCSU type 2b Overlap, and Non-classifiable, using an endotype stratification algorithm adapted from Sella et al., with biomarker and clinical criteria informed by the PURIST and CORSA studies.^4,5,7,8^ Because direct functional assays were not available, these classifications were considered surrogate representations of underlying immune mechanisms rather than definitive biological endotypes.

ASST was used as the initial stratification step, followed by assessment of total IgE, concomitant atopic disease, and autoimmune-associated biomarkers, including peripheral eosinophil and basophil counts and serum IgG anti-TPO level.

An autoimmune-associated biomarker was defined as eosinopenia (< 0.05 G/L), basopenia (< 0.01 G/L), or elevated IgG anti-TPO (≥ 34 IU/mL). A total IgE level < 40 kU/L was considered a type IIb-associated feature.^3^

Among ASST-positive patients, those with at least one autoimmune-associated biomarker and total IgE < 40 kU/L and no concomitant atopic disease were classified as aiCSU type 2b. Patients with at least one autoimmune-associated biomarker and total IgE ≥ 40 kU/L or concomitant atopic disease were classified as Type 1/AiCSU type 2b Overlap. ASST-positive patients without any autoimmune-associated biomarker were classified as Non-classifiable. Among ASST-negative patients, those with at least one autoimmune-associated biomarker were classified as Non-classifiable, regardless of total IgE or atopic status. Among patients without autoimmune-associated biomarkers, those with total IgE ≥ 40 kU/L or concomitant atopic disease were classified as aaCSU type 1, whereas those with total IgE < 40 kU/L and no concomitant atopic disease were classified as Non-classifiable.

**Figure 1.**
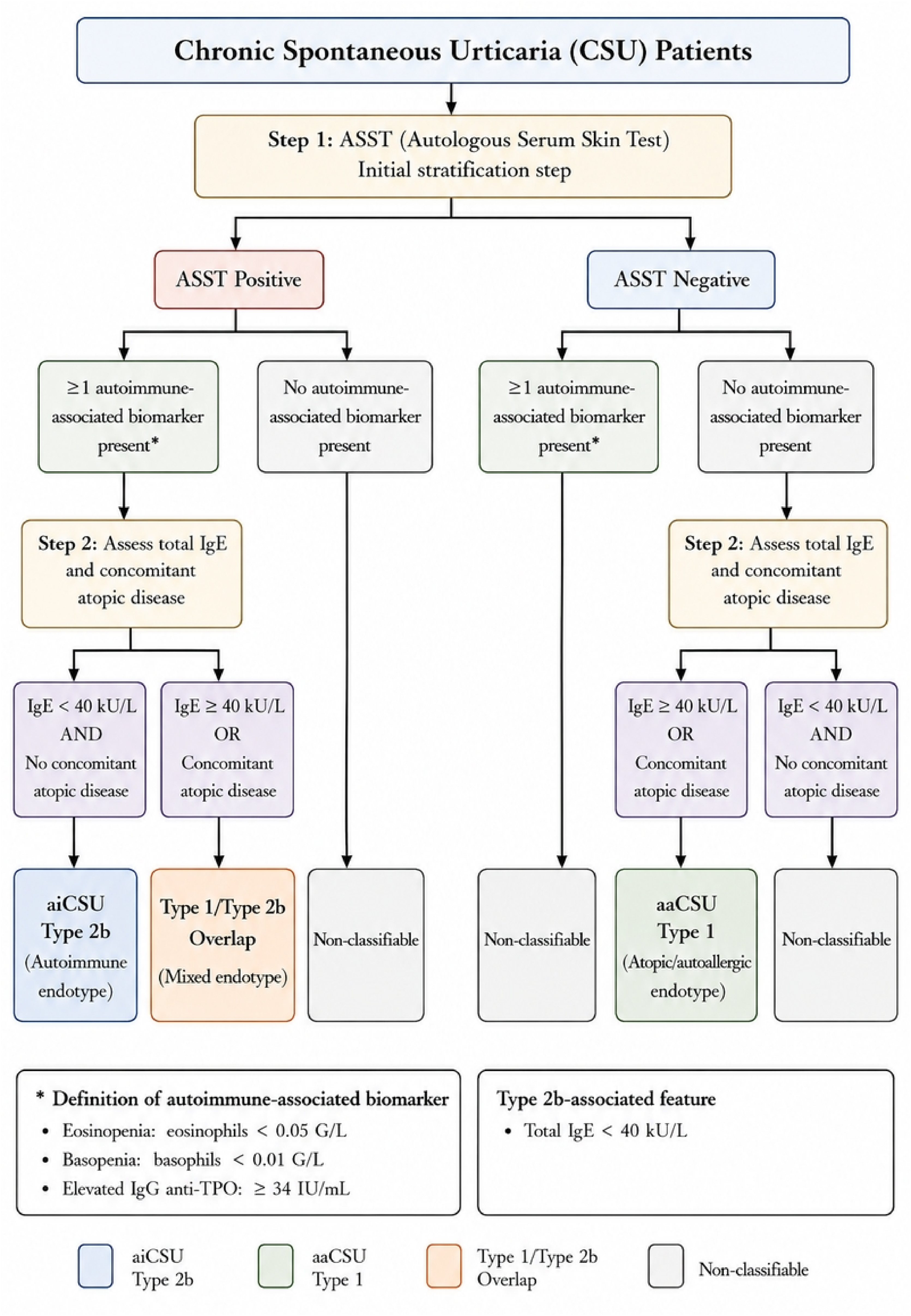
Algorithm for surrogate biomarker-based endotype classification in CSU.

### STATISTICAL ANALYSIS

Statistical analyses were performed using Stata version 17.0 (StataCorp LLC, College Station, TX, USA). Continuous variables were assessed for distribution using the Shapiro–Wilk test. Normally distributed variables are presented as mean ± standard deviation (SD), whereas non-normally distributed variables are presented as median (interquartile range [IQR]). Categorical variables are presented as frequencies and percentages.

Normally distributed continuous variables were compared using one-way analysis of variance (ANOVA), whereas non-normally distributed variables were compared using the Kruskal–Wallis test followed by Dunn’s post hoc test for pairwise comparisons. Categorical variables were compared using the Pearson chi-square test or Fisher’s exact test, as appropriate, with Bonferroni adjustment for multiple pairwise comparisons.

Within the Non-classifiable subgroup, multivariable logistic regression analysis was performed to identify factors independently associated with ASST positivity. Adjusted odds ratios (aORs) and 95% confidence intervals (CIs) were reported. Associations between continuous variables were assessed using Spearman’s rank correlation coefficient. All tests were two-sided, and p < 0.05 was considered statistically significant.

### ETHICAL CONSIDERATIONS

The study was approved by the institutional Ethics Committee (Approval No. 134/HĐĐĐ-BVDLTW, November 27, 2025).

## RESULTS

Among the 1,534 patients included in the study, Non-classifiable was the most prevalent immune profile (50.4%; 773/1,534), followed by aaCSU type 1 (33.5%; 514/1,534) and Overlap (13.4%; 205/1,534), while aiCSU type 2b was the least common profile (2.7%; 42/1,534)

### Clinical Characteristics of the Study Population

Among the 1,534 patients with CSU, the mean age was 36.8 ± 14.0 years, and 63.1% (968/1,534) were female. The mean age at disease onset was 35.8 ± 14.0 years, while the median disease duration was 3 months (IQR, 2–7 months). Angioedema was present in 31.7% (486/1,534) of patients, and 18.8% (288/1,534) had concomitant chronic inducible urticaria. The mean UAS7 score was 24.0 ± 10.4, with 53.7% (824/1,534) of patients having a UAS7 score ≥28, indicating a high burden of disease activity in this cohort.

Age differed significantly across the four immune profiles (p = 0.003), with the Overlap group being older than aaCSU type 1 and Non-classifiable groups (adjusted p = 0.002 and 0.013, respectively). Age at disease onset also differed (p = 0.0077), with later onset in the Overlap group than in aaCSU type 1 and Non-classifiable groups (adjusted p = 0.006 and 0.027, respectively); disease duration did not differ significantly (p = 0.272).

Female predominance differed across profiles (p < 0.001), with the highest proportions in aiCSU type 2b and Overlap groups. The Overlap group had a higher proportion of females than aaCSU type 1 and Non-classifiable groups (adjusted p < 0.001 and 0.001, respectively).

Angioedema prevalence differed significantly across profiles (p < 0.001), being highest in the Overlap group. It was more frequent in the Non-classifiable than in the type 1 group (adjusted p = 0.007) and in the Overlap than in the aaCSU type 1, aiCSU type 2b, and Non-classifiable groups (adjusted p < 0.001, 0.011, and 0.040, respectively).

The prevalence of concomitant CIndU also differed significantly across profiles (p < 0.001), with the highest prevalence observed in the aaCSU type 1 group. CIndU was more frequent in the aaCSU type 1 group than in the Non-classifiable and Type 1/Type 2b Overlap groups (both adjusted p < 0.001) and the aiCSU type 2b group (adjusted p = 0.021).

Disease activity was comparable across profiles, with no significant differences in mean UAS7 (p = 0.900) or the proportion of patients with UAS7 ≥28 (p = 0.95).

### Laboratory Findings and Biomarker Characteristics

Regarding laboratory findings, the median peripheral eosinophil count was 0.11 G/L (IQR, 0.06–0.18), with eosinopenia observed in 17.01% (261/1,534) of patients. The median basophil count was 0.04 G/L (IQR, 0.02–0.05), and basopenia was present in 3.0% (46/1,534). The median CRP level was 1.07 mg/dL (IQR, 0.47–2.72), with elevated CRP observed in 14.2% (205/1,450) of patients with available measurements. Total IgE had a median level of 187.5 kU/L (IQR, 103.5–342). The median IgG anti-TPO level was 6.09 IU/mL (IQR, 0.64–14.01), with IgG anti-TPO positivity observed in 9.3% (142/1,534) of patients. Overall, ASST was positive in 52.7% (808/1,534) of patients.

### N/A means not applicable because the biomarker contributed to profile assignment

Several immune biomarkers differed significantly across the four immune profiles. Eosinophil counts differed significantly (p < 0.001), with higher counts in the aaCSU type 1 group than in aiCSU type 2b, Overlap, and Non-classifiable groups (all adjusted p < 0.001). The Non-classifiable group also had higher eosinophil counts than aiCSU type 2b (adjusted p = 0.0196) and Overlap groups (adjusted p < 0.001), whereas aiCSU type 2b and Overlap showed no significant difference (adjusted p = 0.0739). Eosinopenia also differed significantly across profiles (p < 0.001), with a higher prevalence in the Overlap group than in aiCSU type 2b and Non-classifiable groups (55.1% vs. 26.2% and 15.1%, respectively; both adjusted p < 0.001).

Basophil counts differed significantly across profiles (p = 0.001), with higher counts in aaCSU type 1 and Non-classifiable groups than in the Overlap group (both adjusted p < 0.001). Basopenia also differed significantly across immune profiles (p < 0.001). It was most frequent in the Type 1/Type 2b Overlap group (12.2%; 25/205), compared with 0% (0/42) in the aiCSU type 2b group and 2.7% (21/773) in the Non-classifiable group (adjusted p = 0.033 and <0.001, respectively). Basopenia was not observed in the aiCSU type 2b group.

Median CRP levels did not differ significantly across immune profiles (p = 0.34), nor did the prevalence of elevated CRP (14.3%, 10.3%, 15.5%, and 13.9%, respectively; p = 0.840).

Total IgE differed significantly across profiles (p < 0.001), with markedly lower levels in the aiCSU type 2b group than in the aaCSU type 1, Overlap, and Non-classifiable groups (all adjusted p < 0.001). No significant differences were observed among aaCSU type 1, Overlap, and Non-classifiable groups (all adjusted p ≥ 0.104). IgG anti-TPO levels differed significantly across profiles (p = 0.001), with higher levels in the Overlap group than in aaCSU type 1, aiCSU type 2b, and Non-classifiable groups (adjusted p < 0.001, 0.038, and <0.001, respectively). The prevalence of elevated IgG anti-TPO also differed significantly (p < 0.001), being higher in the Overlap group than in aiCSU type 2b (36.1% vs. 14.3%; adjusted p = 0.002) and Non-classifiable groups (36.1% vs. 8.0%; adjusted p < 0.001). In contrast, CRP levels and the proportion of patients with elevated CRP did not differ significantly across profiles (p = 0.34 and 0.8404, respectively). Within the Non-classifiable group, 561/773 (72.5%) patients were ASST-positive and 212/773 (27.5%) were ASST-negative.

**Figure 2.**
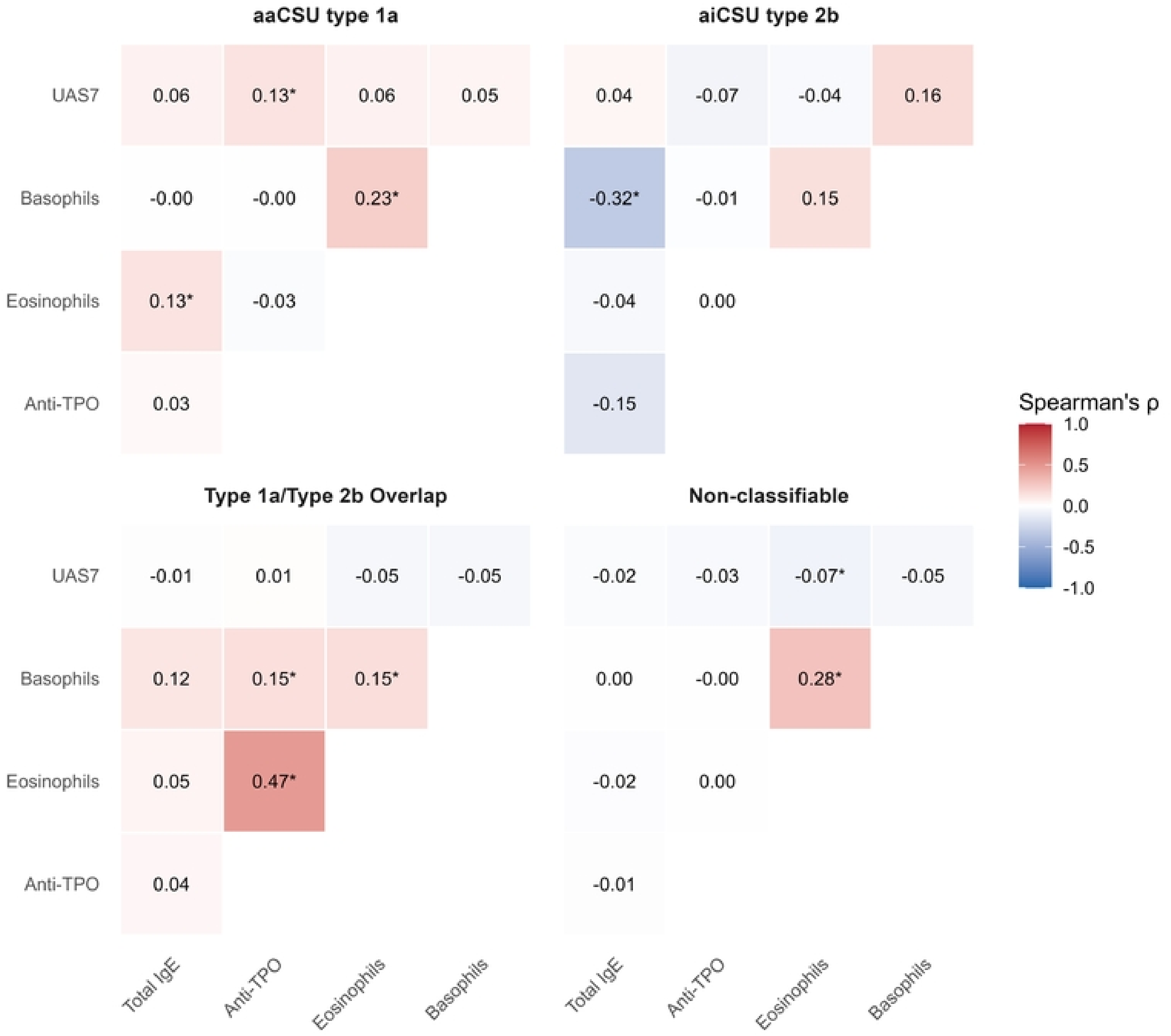
Correlations among clinical and immune biomarkers. Values represent Spearman’s ρ. An asterisk (*) indicates P < 0.05.

Spearman correlation analysis showed generally weak associations among immune biomarkers and disease activity across the four immune profiles. In aaCSU type 1, total IgE correlated weakly with eosinophil count (ρ = 0.129, P = 0.004), while eosinophil and basophil counts were positively correlated (ρ = 0.229, P < 0.001). In aiCSU type 2b, total IgE was inversely correlated with basophil count (ρ = −0.323, P = 0.037). The strongest association was observed in the Overlap group between anti-TPO and eosinophil count (ρ = 0.473, P < 0.001). In the Non-classifiable group, eosinophil and basophil counts were positively correlated (ρ = 0.286, P < 0.001). Overall, IgE and anti-TPO showed minimal correlation, and UAS7 showed no consistent associations with the evaluated biomarkers.

### Heterogeneity within the Non-classifiable Profile

**Figure 3.**
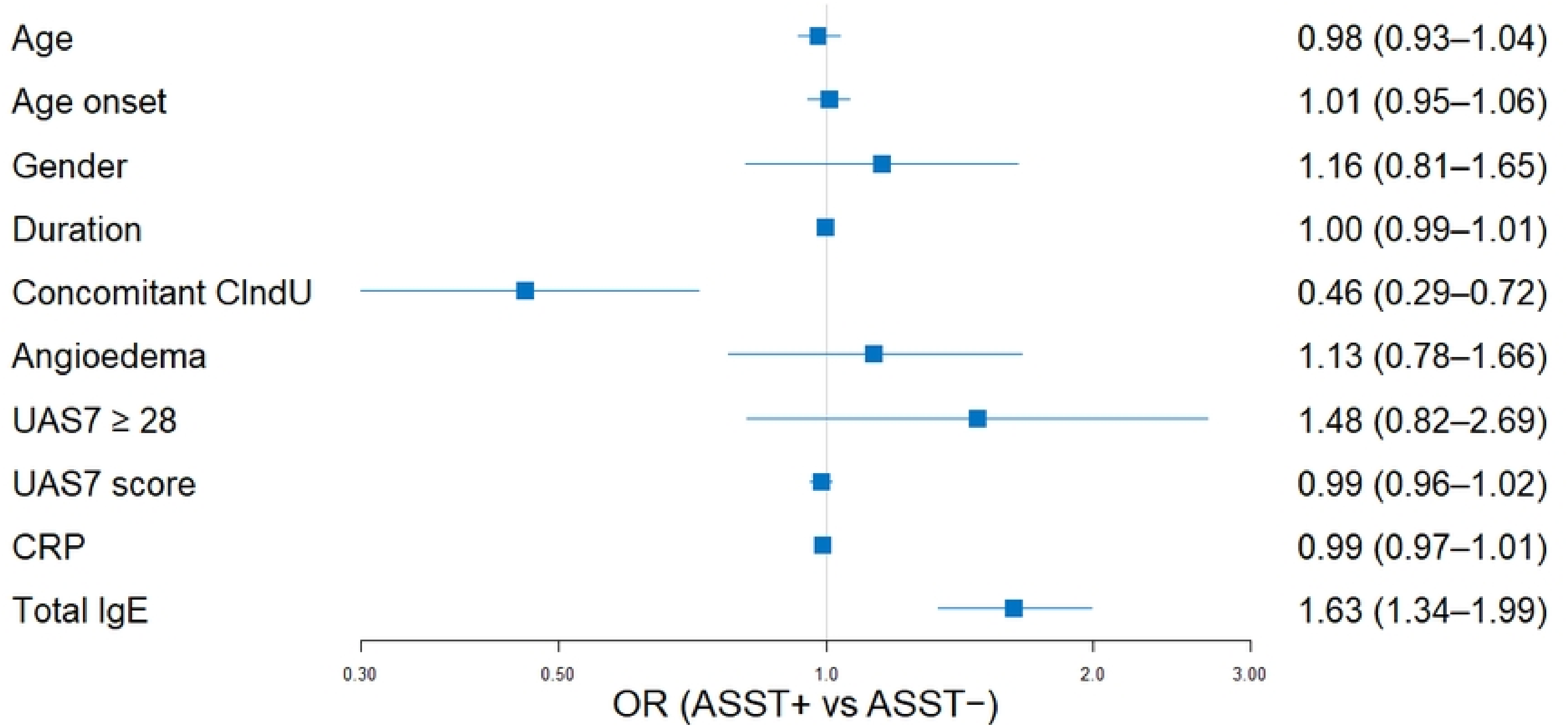
Multivariable factors associated with ASST positivity in the Non-classifiable group. ORs and 95% CIs were estimated using multivariable logistic regression, with ASST positivity as the outcome. Age and age at onset, years; gender, female versus male; disease duration, months; CRP, mg/L; total IgE, kU/L. Because ASST status contributed to the surrogate endotype classification algorithm, these associations should be interpreted with caution.

Within the Non-classifiable subgroup, higher total IgE was independently associated with increased odds of ASST positivity (aOR, 1.63; 95% CI, 1.34–1.99), whereas concomitant CIndU was associated with lower odds of ASST positivity (aOR, 0.46; 95% CI, 0.29–0.72). No independent associations were observed for age, sex, disease duration, angioedema, UAS7, or CRP.

## DISCUSSION

The baseline characteristics of our cohort (n = 1,534) were broadly consistent with international CSU populations. The mean age was 36.8 ± 14.0 years, with a mean age at disease onset of 35.8 ± 14.0 years, comparable to the young-to-middle-aged distribution reported in international cohorts.^9,10^ Female patients accounted for 63.1%, lower than the >70% typically reported in several Western and Latin American cohorts, but similar to the 61.3% reported in a large Vietnamese cohort.^5,7,11^ Angioedema was present in 31.7%, lower than the 40%–75% reported in several Western and Latin American cohorts, but higher than some East Asian reports.^12,13^

Despite the relatively moderate prevalence of angioedema, disease activity was substantial, with a mean UAS7 of 24.0 ± 10.4 and 53.7% of patients having UAS7 ≥28. This was comparable to the high baseline disease activity reported in symptomatic clinical trial populations.^14^ Notably, the median disease duration was only 3 months (IQR, 2–7 months), substantially shorter than that reported in several Western tertiary-care cohorts but consistent with previous Vietnamese data.^7,12^ The short disease duration may be partly related to early presentation at our tertiary dermatology center, particularly among patients with more symptomatic disease. Thus, our cohort was characterized by high disease activity despite relatively short disease duration at presentation.

The overall biomarker profile further demonstrated substantial immunological heterogeneity. Median total IgE was 187.5 kU/L (IQR, 103.5–342), higher than values reported in several Western cohorts, including the German registry (median, 61.0 IU/mL) and PURIST (approximately 102–108 IU/mL among non-autoimmune patients).3,^15^ Eosinopenia was observed in 17.0% of patients, broadly comparable to previous international reports, whereas basopenia was less frequent (3.0%). The relatively low prevalence of basopenia may partly reflect limitations in measuring very low basophil counts using routine automated hematology analyzers and therefore should not be interpreted in isolation.^7^ ASST was positive in 52.7% of patients, broadly consistent with the approximately 40%–50% prevalence reported internationally.^16^

The CORSA study demonstrated only partial concordance between ASST and basophil functional activity, supporting the use of ASST alongside complementary clinical and laboratory markers rather than as a standalone marker.^4^ This approach is also supported by data from Vietnam, where BHRA was positive in 9.5% of 388 patients who underwent both ASST and BHRA.^17^ Accordingly, we used ASST as the initial gatekeeper: ASST positivity excluded patients from the aaCSU type 1 classification pathway, whereas ASST-negative patients were subsequently evaluated using total IgE and concomitant atopic disease as surrogate markers supporting an aaCSU type 1-associated profile. ASST-positive patients were further assessed using total IgE, eosinophil and basophil counts, anti-TPO, and atopic status to define the final immune profile. This conservative strategy intentionally accepted a larger Non-classifiable group to apply stricter criteria to aaCSU type 1 and aiCSU type 2b profiles and reduce misclassification based on individual surrogate biomarkers.

The distribution of surrogate biomarker-defined immune profiles in our large Vietnamese cohort (n = 1,534) differed from several previously reported cohorts. The Non-classifiable profile was the most prevalent in our study (50.4%), exceeding the proportion reported in Western cohorts, such as the study by Lang et al., in which approximately 41% of patients did not fit the classical type I or type IIb categories.^8^ This finding may reflect the more stringent biomarker-based classification used in our study, in which patients with discordant or insufficient features were not assigned to a predefined profile. Our distribution also differed substantially from the Brazilian cohort reported by Sella et al. (2023), which included a larger Overlap group (51%) and a smaller Non-classifiable group (2%).^5^ Differences in classification criteria, particularly the use of laboratory thresholds and the definition of type I-associated features, may partly account for these discrepancies. The aiCSU type 2b profile represented only 2.7% of our cohort, lower than the 8% reported in PURIST using stringent functional criteria.^3^ However, direct comparisons should be interpreted cautiously because the underlying classification methods were not equivalent.

aaCSU type 1 group showed a predominantly IgE-associated pattern, with relatively younger age, earlier disease onset, and the highest prevalence of concomitant CIndU. **(Table 1)** This is broadly consistent with previous descriptions of type I-associated CSU, in which higher total IgE levels and concomitant inducible urticaria are more frequently observed. The higher prevalence of CIndU in our aaCSU type 1 group was also consistent with findings from the CURE registry.^18^ However, these clinical characteristics are not specific to aaCSU type 1 and should therefore be interpreted as features associated with, rather than defining, this immune profile. Despite these immunological differences, disease activity did not differ significantly across the four profiles, suggesting that surrogate biomarker-defined profiles may reflect underlying immune characteristics rather than current symptom burden. Thus, UAS7 alone may not fully capture the immunological heterogeneity of CSU.

**Table 1.** Demographic and clinical characteristics of patients with CSU according to surrogate biomarker-defined endotype.

|  | CSU<br>(n=1534) | aaCSU type 1<br>(n=514) | aiCSU type 2b<br>(n=42) | overlap<br>(n=205) | Non-classifiable<br>(n=773) | *P* |
|---|---|---|---|---|---|---|
| Age (Mean±SD) (years) | 36,8 ± 14 | 35,9 ± 14,1 | 35,3 ± 11,4 | 40,1 ± 14 | 36,7 ± 14 | 0,003* |
| Sex: female (%, n) | 63,1% (968) | 58,4% (300) | 76,2% (32) | 75,1% (154) | 62,4% (482) | <0,001** |
| Age onset (Mean±SD) (years) | 35,8 ± 14 | 35 ± 14,2 | 34 ± 11,8 | 38,8±14,2 | 35,7 ± 14 | 0,007* |
| Duration Median (IQR) (months) | 3 (2-7) | 4 (2-10) | 4 (2-7) | 3 (2-6) | 3 (2-6) | 0,27*** |
| Angioedema (%, n) | 31,7% (486) | 25,1% (129) | 21,4% (9) | 43,9% (90) | 33,4% (258) | <0,001** |
| Concomitant CIndU (%, n) | 18,8% (288) | 27,6% (142) | 11,9% (5) | 11,2% (23) | 15,3% (118) | <0,001** |
| UAS7 scores (Mean±SD) | 24,0 ± 10,4 | 24 ± 10 | 23,3 ±11,5 | 24±10,7 | 23,9±10,5 | 0,9* |
| UAS7 ≥ 28 (%, n) | 53,7% (824) | 53,5% (275) | 50% (21) | 53,2% (109) | 54,2% (419) | 0,95** |

*(\*oneway ANOVA test, \*\*Fisher's exact, \*\*\*Kruskal-Wallis)*

**Table 2.**
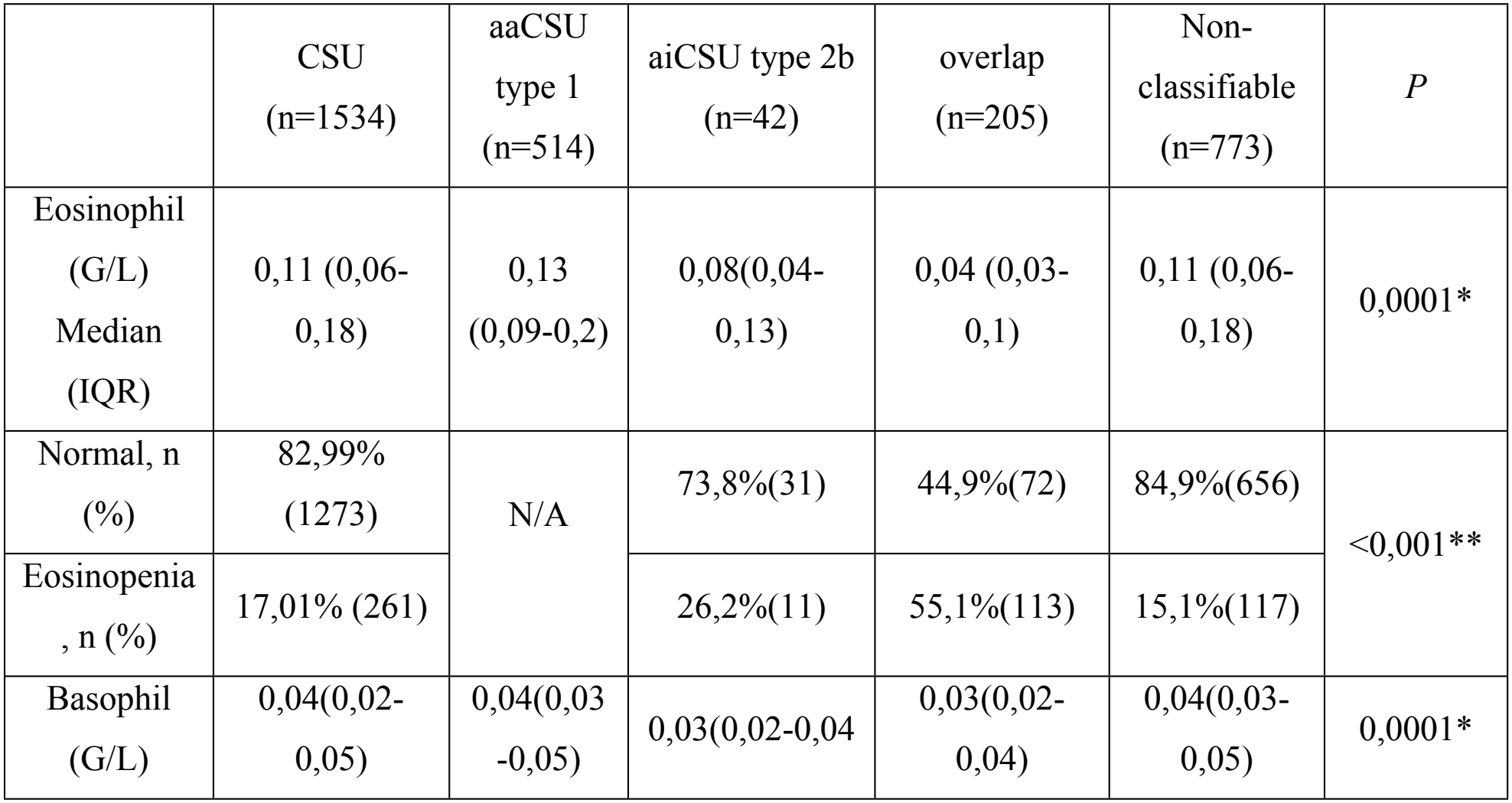
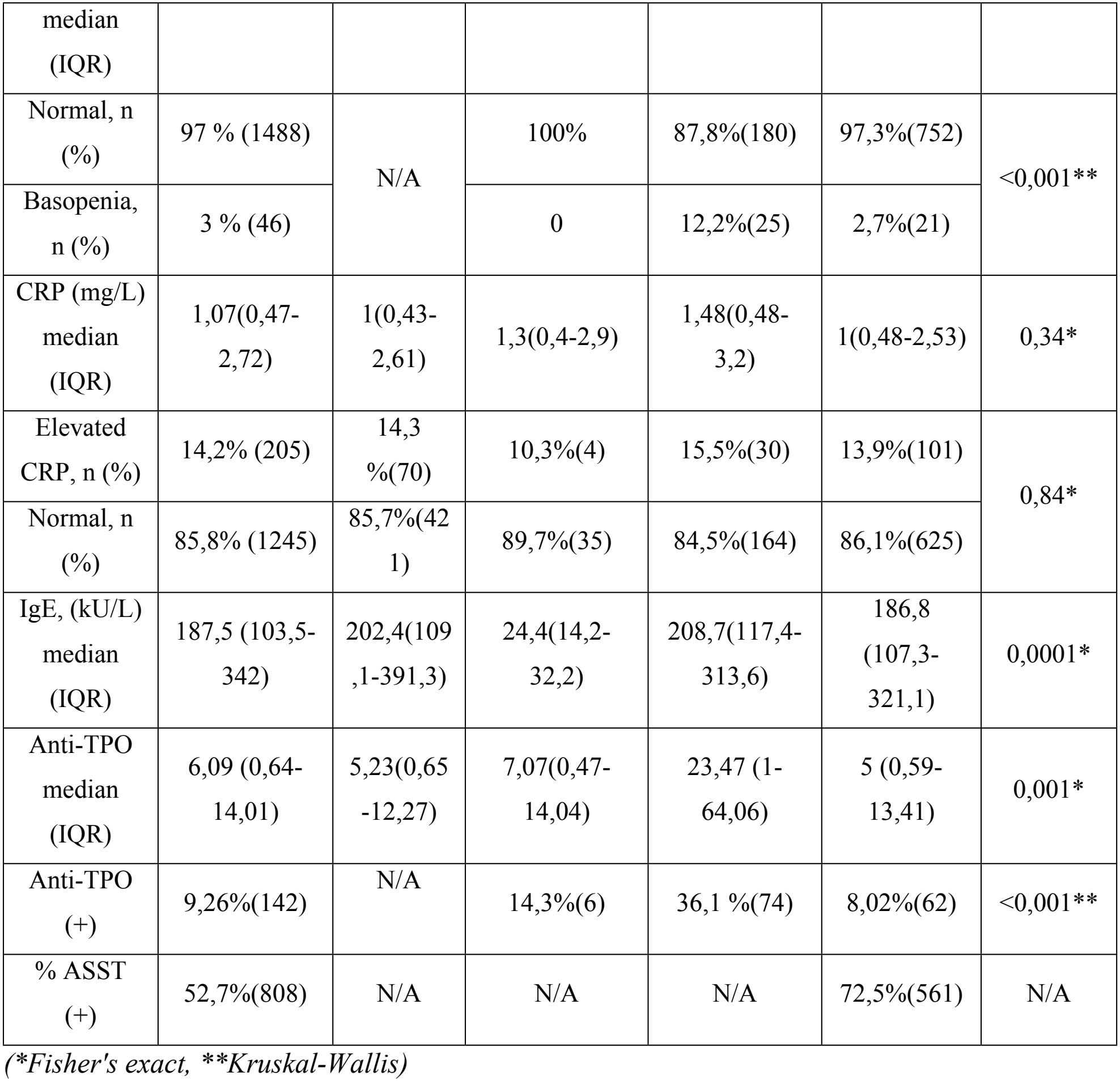
Laboratory and biomarker findings according to immune profile in patients with CSU.

|  | CSU (n=1534) | aaCSU type 1 (n=514) | aiCSU type 2b (n=42) | overlap (n=205) | Non-classifiable (n=773) | *P* |
|---|---|---|---|---|---|---|
| Eosinophil (G/L) Median (IQR) | 0,11 (0,06-0,18) | 0,13 (0,09-0,2) | 0,08(0,04-0,13) | 0,04 (0,03-0,1) | 0,11 (0,06-0,18) | 0,0001* |
| Normal, n (%) | 82,99% (1273) | N/A | 73,8%(31) | 44,9%(72) | 84,9%(656) | <0,001** |
| Eosinopenia, n (%) | 17,01% (261) |  | 26,2%(11) | 55,1%(113) | 15,1%(117) |  |
| Basophil (G/L) median (IQR) | 0,04(0,02-0,05) | 0,04(0,03-0,05) | 0,03(0,02-0,04 | 0,03(0,02-0,04) | 0,04(0,03-0,05) | 0,0001* |
| Normal, n (%) | 97 % (1488) | N/A | 100% | 87,8%(180) | 97,3%(752) | <0,001** |
| Basopenia, n (%) | 3 % (46) |  | 0 | 12,2%(25) | 2,7%(21) |  |
| CRP (mg/L) median (IQR) | 1,07(0,47-2,72) | 1(0,43-2,61) | 1,3(0,4-2,9) | 1,48(0,48-3,2) | 1(0,48-2,53) | 0,34* |
| Elevated CRP, n (%) | 14,2% (205) | 14,3 %(70) | 10,3%(4) | 15,5%(30) | 13,9%(101) | 0,84* |
| Normal, n (%) | 85,8% (1245) | 85,7%(421) | 89,7%(35) | 84,5%(164) | 86,1%(625) |  |
| IgE, (kU/L) median (IQR) | 187,5 (103,5-342) | 202,4(109,1-391,3) | 24,4(14,2-32,2) | 208,7(117,4-313,6) | 186,8 (107,3-321,1) | 0,0001* |
| Anti-TPO median (IQR) | 6,09 (0,64-14,01) | 5,23(0,65-12,27) | 7,07(0,47-14,04) | 23,47 (1-64,06) | 5 (0,59-13,41) | 0,001* |
| Anti-TPO (+) | 9,26%(142) | N/A | 14,3%(6) | 36,1 %(74) | 8,02%(62) | <0,001** |
| % ASST (+) | 52,7%(808) | N/A | N/A | N/A | 72,5%(561) | N/A |

*(\*Fisher's exact, \*\*Kruskal-Wallis)*

The aiCSU type 2b group showed the clearest autoimmune-associated pattern, characterized by markedly lower total IgE and a higher prevalence of eosinopenia. This low-IgE phenotype is consistent with previous studies, including PURIST, in which functionally defined type IIb aiCSU was associated with substantially lower IgE levels. The prevalence of eosinopenia in our aiCSU type 2b group was also comparable to that reported in PURIST. The aiCSU type 2b group showed a marked female predominance, whereas differences in age and age at disease onset were less consistent across pairwise comparisons. Previous studies have similarly associated autoimmune-associated CSU features with older age, later disease onset, and female sex.^7^ However, given the cross-sectional nature of our study, these characteristics should be interpreted as group-level associations rather than evidence of temporal trajectories or changes in immune phenotype over time. Notably, absolute basopenia was not observed in the aiCSU type 2b group. This differs from previous reports of functionally defined type IIb CSU and may partly reflect the small sample size (n = 42) and limitations of routine automated measurement at very low basophil counts. Therefore, the absence of absolute basopenia should not be interpreted as evidence against an autoimmune-associated profile.

The Type 1/Type 2b Overlap group showed relatively preserved total IgE compared with the aiCSU type 2b group, together with higher anti-TPO levels, more frequent eosinopenia, and lower basophil counts. This combination included features associated with both type 1 and type 2b profiles. Although basophil counts were lower in this group, absolute basopenia was relatively uncommon, indicating that lower mean basophil counts did not necessarily translate into fulfillment of the predefined basopenia threshold. Angioedema was more frequent in the Overlap group than in the other profiles. This finding differs from Sella et al., who did not observe significant differences in angioedema across the corresponding profiles, although their Non-Type I/IIb group was relatively small.^5^ Previous studies have reported a higher frequency of angioedema among patients with autoimmune-associated features.^7^ Whether the higher frequency observed in our Overlap group reflects the coexistence of type 1- and type 2b-associated features remains uncertain. Importantly, UAS7 did not differ significantly across profiles, suggesting that the higher frequency of angioedema was not accompanied by greater overall disease activity.

The Non-classifiable group was the largest profile (50.4%) and showed no clear pattern corresponding to aaCSU type 1, aiCSU type 2b, or the Overlap profile. Despite its heterogeneous biomarker pattern, disease activity was broadly similar to that of the other profiles, suggesting that this group was not simply defined by greater or lower disease severity. The large size of this group may reflect the conservative classification strategy, in which patients with discordant or insufficient biomarker features were not forced into a predefined profile. Further stratification according to ASST status provided evidence of additional heterogeneity within this group. Higher total IgE was independently associated with ASST positivity (aOR, 1.63; 95% CI, 1.34–1.99), whereas concomitant CIndU was associated with lower odds of ASST positivity (aOR, 0.46; 95% CI, 0.29–0.72). The association between higher IgE and ASST positivity may be compatible with autoreactivity occurring within a relatively type I-skewed immune background rather than classical type IIb-associated autoimmunity. However, this interpretation cannot be confirmed without direct assessment of autoreactive IgE or functional basophil activity. Conversely, lower odds of ASST positivity among patients with concomitant CIndU suggest additional clinical heterogeneity, although the biological basis remains uncertain. Taken together, the Non-classifiable group may represent a heterogeneous residual category rather than a biologically uniform group. Importantly, these findings should not be interpreted as defining additional biological endotypes. **(Figure 3)**

### Correlation patterns among immune biomarkers

Spearman correlation analysis further underscored the multidimensional nature of the immune response in CSU. The generally weak interrelationships among IgE, eosinophils, basophils, and anti-TPO suggest that these biomarkers reflect complementary rather than interchangeable components of CSU immunobiology. Notably, the strongest association was observed between anti-TPO and eosinophil counts in the Type 1a/Type 2b Overlap group (ρ = 0.473, P < 0.001), suggesting a potential link between autoimmune-associated serological features and eosinophil-related inflammation in patients with mixed immune characteristics. Within the large Non-classifiable group, the positive association between eosinophil and basophil counts (ρ = 0.286, P < 0.001) further points to heterogeneity that is not readily captured by the predefined biomarker profiles. The lack of consistent relationships between UAS7 and immune biomarkers also suggests that clinical disease activity may not adequately reflect the underlying immunological architecture of CSU. **(Figure 2)**

Our study has several limitations. First, the retrospective cross-sectional design precludes causal inference, and observed associations should therefore be interpreted cautiously. Second, immune profiles were defined using surrogate biomarkers rather than direct functional assays. BAT, BHRA, autoreactive IgE, and IgG autoantibodies against FcεRI or IgE were not available; therefore, the identified profiles should not be regarded as definitive biological endotypes. Third, ASST is an indirect measure of serum autoreactivity and has limited concordance with functionally defined type IIb CSU. Thus, the association between higher total IgE and ASST positivity should be interpreted as a biomarker association rather than direct evidence of IgE-mediated autoallergy. The small aiCSU type 2b subgroup (n = 42) and unequal ASST subgroups within the Non-classifiable group also limited the precision of subgroup analyses. Finally, some biomarkers used for classification were subsequently examined in subgroup analyses, so certain associations may partly reflect the classification framework itself. Treatment response and longitudinal outcomes were not assessed. Prospective studies incorporating functional autoimmune assays and longitudinal treatment outcomes are needed to establish the biological and clinical relevance of these surrogate immune profiles.

## SUMMARY

In this large Vietnamese cohort of 1,534 patients with CSU, surrogate biomarker-defined immune profiles demonstrated substantial immunological heterogeneity despite comparable disease activity across groups. Non-classifiable was the most prevalent profile (50.4%), followed by aaCSU type 1 (33.5%), Type 1/AiCSU type 2b Overlap (13.4%), and aiCSU type 2b (2.7%). The aaCSU type 1 group showed a predominantly IgE-associated pattern and a higher prevalence of concomitant CIndU, whereas the aiCSU type 2b group was characterized by markedly lower total IgE and more frequent eosinopenia. The Overlap group demonstrated concurrent type 1- and aiCSU type 2b-associated features, including relatively preserved IgE, elevated anti-TPO, eosinopenia, and lower basophil counts. Further analysis of the Non-classifiable group revealed additional heterogeneity according to ASST status, with higher total IgE independently associated with ASST positivity and concomitant CIndU associated with lower odds of ASST positivity. Overall, these findings support CSU as an immunologically heterogeneous disease and suggest that surrogate biomarker-defined profiles may capture overlapping immune patterns not reflected by disease activity alone. However, these profiles should not be considered definitive biological endotypes, and prospective studies incorporating functional assays are needed to establish their biological and clinical relevance.

## References

1. Zuberbier T, Abdul Latiff AH, Abuzakouk M, et al. The international EAACI/GA²LEN/EuroGuiDerm/APAAACI guideline for the definition, classification, diagnosis, and management of urticaria. Allergy. 2022;77(3):734–766. doi:10.1111/all.15090

2. Wong D, Waserman S, Sussman GL. Endotypes of chronic spontaneous urticaria and angioedema. J Allergy Clin Immunol. 2025;156(1):17–23. doi:10.1016/j.jaci.2025.04.004

3. Schoepke N, Asero R, Ellrich A, et al. Biomarkers and clinical characteristics of autoimmune chronic spontaneous urticaria: results of the PURIST Study. Allergy. 2019;74:2427–2436. doi:10.1111/all.13949

4. Marcelino J, Baumann K, Skov PS, et al. What basophil testing tells us about CSU patients—results of the CORSA Study. Front Immunol. 2021;12:742470. doi:10.3389/fimmu.2021.742470

5. Sella JA, Ferriani MPL, Melo JML, et al. Endotype I and aiCSU type 2b autoimmune chronic spontaneous urticaria: using common clinical tools for endotyping patients with CSU. J Allergy Clin Immunol Glob. 2023;2(4):100159. doi:10.1016/j.jacig.2023.100159

6. Zuberbier T, Ansari ZA, Abdul Latiff AH, et al. The International Guideline for the Definition, Classification, Diagnosis and Management of Urticaria. Allergy. 2026;81(8):2582–2632. doi:10.1111/all.70210

7. Kolkhir P, Kovalkova E, Chernov A, **et al.** Autoimmune chronic spontaneous urticaria detection with IgG anti-TPO and total IgE. J Allergy Clin Immunol Pract. 2021;9(11):4138–4146.e8. doi:10.1016/j.jaip.2021.07.043.

8. Lang DM, Sheikh J, Joshi S, Bernstein JA. Endotypes, phenotypes, and biomarkers in chronic spontaneous urticaria: Evolving toward personalized medicine. Ann Allergy Asthma Immunol. 2025;134(4):408–417.e3. doi:10.1016/j.anai.2024.10.026

9. Ridge K, Ahmad R, Moran B, et al. Towards personalised therapy in chronic spontaneous urticaria: advancing from endotype to clinical response. Clin Exp Allergy. 2025;55:1070–1082. doi:10.1111/cea.70100

10. Weller K, Maurer M, Bauer A, et al. Epidemiology, comorbidities, and healthcare utilization of patients with chronic urticaria in Germany. J Eur Acad Dermatol Venereol. 2022;36(1):91–99. doi:10.1111/jdv.17724

11. Cuc NTK, My LH, Uyen CN, Doanh LH, Minh VN. Differences in clinical and laboratory characteristics between chronic urticaria subtypes in Vietnam. Tạp Chí Nghiên cứu Y học. 2025;191(6):209–216. doi:10.52852/tcncyh.v191i6.3505

12. Kaplan A, Lebwohl M, Giménez-Arnau AM, Hide M, Armstrong AW, Maurer M. Chronic spontaneous urticaria: Focus on pathophysiology to unlock treatment advances. Allergy. 2023;78(2):389–401. doi:10.1111/all.15603

13. Türk M, Bizjak-Suran M, Can PK, et al. Clinical phenotypes and molecular endotypes of chronic urticaria: linking clinical expression to underlying immune mechanisms. Asia Pac Allergy. 2026;16(2):107–122. doi:10.5415/apallergy.0000000000000279

14. Casale TB, Saini SS, Ben-Shoshan M, et al. Dupilumab in Patients With Chronic Spontaneous Urticaria: Phase 3 LIBERTY-CSU CUPID Randomized Clinical Trials. JAMA Dermatol. 2026;162(4):350–358. doi:10.1001/jamadermatol.2025.6023

15. Bizjak M, Košnik M. Key differences between chronic inducible and spontaneous urticaria. Front Allergy. 2024;5:1487831. doi:10.3389/falgy.2024.1487831

16. Baumann K, Marcelino J, Skov PS, et al. Autologous serum skin test reactions in chronic spontaneous urticaria differ from heterologous cell reactions. J Eur Acad Dermatol Venereol. 2021;35:1338–1345. doi:10.1111/jdv.17131

17. My NTT, My LH, Minh VN, Baumann K, Skov PS, Doanh LH. Clinical and Laboratory Characteristics of Patients with Chronic Spontaneous Urticaria in a Vietnamese Population. Int Arch Allergy Immunol. 2026;187(7):774-784. doi:10.1159/000548391

18. Kovalkova E, Fomina D, Borzova E, et al. Comorbid Inducible Urticaria Is Linked to Non-Autoimmune Chronic Spontaneous Urticaria: CURE Insights. J Allergy Clin Immunol Pract. 2024;12(2):482–490.e1. doi:10.1016/j.jaip.2023.11.029

